# Force Field Steering for Ligand Geometry in Diffusion-Based Structure Prediction

**DOI:** 10.64898/2026.11.26.769546

**Authors:** Siyoung Kim

## Abstract

Co-folding models predict protein-ligand complexes at scale from a protein sequence and a ligand SMILES. The ligand geometry they generate, however, is largely insensitive to the chemical state of the ligand. A saturated ring may be returned with the geometry of its aromatic counterpart, and acetylacetone with the same conformation whether it is specified as keto or enol. I introduce force field (FF) steering, which runs Langevin dynamics with an all-atom ligand FF during diffusion to restore this sensitivity. At each reverse diffusion step, the network’s denoised estimate is displaced with the ligand energy, perturbed by Langevin noise, and selected among parallel particles by Feynman-Kac (FK) resampling. On 15 small molecules whose conformational preferences depend on hybridization, protonation or tautomeric state, the existing models ignore these distinctions: cyclohexane is generated flat and with aromatic bond lengths, and the two acetylacetone tautomers are identical. FF steering recovers the saturated ring geometry and guides the protomer- and tautomer-dependent conformations. In a protein-ligand context, 52 FDA-approved kinase inhibitors were co-folded with their protein targets from the correct SMILES and from an adversarial SMILES in which every aromatic ring was saturated. FF steering restores the non-planar ring geometry that the adversarial SMILES demands inside the pocket, and leaves the correct ligand planar. The pose itself, however, remains governed by the learned prior. The method attaches to existing models with no retraining and no change in weights, and is demonstrated on Boltz-1, Boltz-2 and BioEmu2 with the MMFF and GAFF2 ligand force fields.

**SIGNIFICANCE STATEMENT:** Co-folding models predict protein-ligand structures at scale, but the ligand geometry they produce is largely blind to chemistry. A saturated ring is returned looking like an aromatic one, and different protomers and tautomers are predicted with the similar conformation. I show that this sensitivity can be restored by applying an all-atom ligand force field during the diffusion process, so that the generated coordinates are both steered and selected by accurate physical energy. Because the correction acts only on the sampling procedure, it attaches to existing models without retraining and without any change to their learned parameters, and I demonstrate it in three prediction models with two different force fields.

## INTRODUCTION

Protein structure, encoded in the amino acid sequence, underlies biological function and its regulation. Structures are determined experimentally by crystallography,^1^ nuclear magnetic resonance,^2^ or electron cryo-microscopy^3^ or studied computationally with physics-based molecular dynamics (MD).^4^ These approaches, however, are low-throughput: only a small fraction of the human proteome has an experimentally resolved structure, to say nothing of the proteomes of other organisms. Once the multiple conformational states a protein can adopt and the many biomolecular partners it can engage are taken into account, conventional approaches alone cannot deliver structural coverage of the proteome and interactome. To address this challenge, deep learning folding models such as AlphaFold,^5,6^ RosettaTTAFold,^7,8^ Boltz,^9,10^ Chai,^11^ BioEmu,^12,13^ OpenFold,^14^ KFold,^15^ and others have been developed to predict structures at scale from sequence alone. Their scalability now extends to modeling the entire proteome. These models can also co-fold a protein sequence with a ligand SMILES, yielding a protein-ligand complex and, often, an associated binding affinity. Accurate predictions would have a significant impact on early-stage drug discovery, increasing the number of viable pipelines and raising throughput.

Scalability, however, has outpaced accuracy. In particular, co-folding accuracy has been criticized for its strong dependence on similarity to the training set.^16^ A kinase orthosteric inhibitor is placed in the correct pose because the pocket is well represented in the training data, whereas an allosteric inhibitor binding a novel pocket is placed far less reliably. This weakness on low-similarity targets limits the use of co-folding for undruggable targets and for allosteric inhibitor development. Strong learned priors have also been reported to override physics.^17^ Mutating residues of the kinase orthosteric pocket to glycine or phenylalanine and co-folding an inhibitor with the mutated sequence leaves the predicted pose essentially unchanged. Likewise, replacing the phosphate groups of adenosine triphosphate (ATP) with tert-butyl or quaternary ammonium groups does not shift its pose in that pocket. Together these observations suggest that co-folding models have not learned physics, or that whatever they have learned is too weak to overcome their priors. One likely cause is the training data itself: deposited structures are largely heavy-atom only, with bond orders and formal charges frequently mis-assigned, and physics-derived quantities such as energy are not incorporated during training. The consequence is a model poorly equipped to handle ligands whose geometry depends sharply on protonation or tautomeric state.

Co-folding models handle two types of inputs differently. The amino acid sequence is processed either through a multiple sequence alignment (MSA) or with a protein language model, so that evolutionary and homologous information can be exploited. The ligand, supplied as a SMILES or a Chemical Component Dictionary (CCD) code, takes a different route: a reference conformer is generated with RDKit or the idealized coordinates of the CCD entry are used. The two inputs are tokenized on different scales, one token per residue for the polymer and one per heavy atom for the ligand, and are combined in the trunk, whose single and pair embeddings then condition the diffusion module that generates heavy-atom coordinates directly. Sampling schemes can be coupled to the reverse diffusion to improve the physical quality of the result. In Boltz-steering, introduced with Boltz-1x and available in Boltz-2 and BioEmu2, a set of flat-bottom potentials penalizing steric clashes, distorted internal geometry and inverted chirality is applied as gradient guidance on the denoised estimate within each diffusion step, and the coordinates are then updated with an Elucidating Diffusion Model (EDM) step.^18^ Feynman-Kac (FK) resampling reweights an ensemble of parallel particles, duplicating those of lower energy and discarding those of higher energy.^19^ These potentials are restraints built to suppress specific violations, not an energy function that depends on the ligand’s chemical state.

To incorporate more physically accurate energy terms, I implemented the MMFF^20^ and GAFF2^21^ ligand force fields in Boltz and BioEmu2 in this study. Within each reverse diffusion step, Langevin dynamics on the denoiser’s prediction, x̂₀(t), under these force fields was performed (Figure 1A). A realistic physical energy (∇*U* in Figure 1A) allows the ligand to sample conformations the force field favors and gives the sampler the capacity to act against the learned priors. Ligand conformations then become dependent on hybridization, protonation and tautomeric state, as specified in the input SMILES, because ligand force field parameters are different between chemical states. I demonstrate this for 15 ligands whose chemical-state-dependent geometry Boltz and BioEmu2 often fail to reproduce. Following this, I then co-fold FDA-approved kinase inhibitors with their respective kinases. Most of these inhibitors carry an aromatic, adenine-mimetic core whose aromatic ring nitrogen atoms accept hydrogen bonds from the protein backbone of the hinge region. Saturating those rings changes the ring nitrogen atoms from hydrogen bond acceptors to donors and destroys the planarity of the core, removing both the electrostatic and the steric complementarity of the ligand to the pocket. Yet when given an adversarial SMILES with the rings reduced, Boltz-1 and BioEmu2 returned the experimentally resolved pose unchanged. Force field guidance does not move the ligand out of that pose, but it does restore the ring geometry the adversarial SMILES demands, so the two inputs become distinguishable by local geometry where they are not distinguishable by pose location. Boltz-2 whose performance was better than Boltz-1 and BioEmu2 but not outstanding in the ligand set was able to discern the correct SMILES and adversarial SMILES and place the ligands differently. The FF steering helped the further refinement of local geometry.

**Figure 1.**
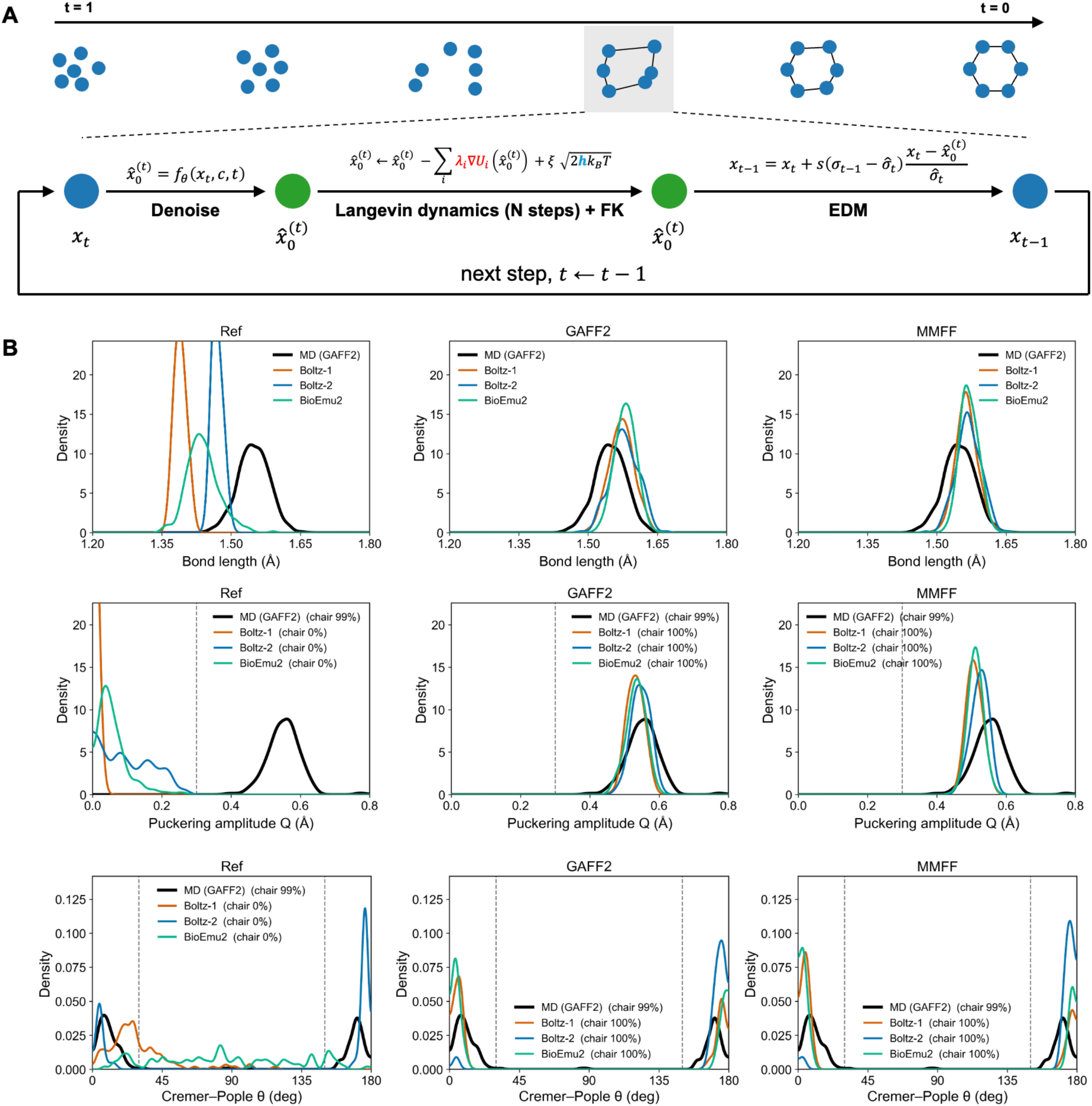
Illustration of FF steering in reverse diffusion and hybridization-dependent ring conformations. (A) At each diffusion step, the denoiser *f_θ_* maps the noisy structure *x_t_* to a predicted clean structure 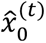. This prediction is refined by Langevin dynamics, driven by force field potentials Uᵢ weighted by λᵢ, with Gaussian noise *ξ* at temperature T and thermal weight h. Feynman-Kac (FK) reweighting and resampling across particles favor low-energy structures. An Elucidating Diffusion Model (EDM) update then produces *x_t_*_−1_, and the process repeats. (B) Cyclohexane: C–C bond length in the top panel, puckering amplitude Q in the middle, and Cremer–Pople θ in the bottom. A chair is defined by Q > 0.3 Å and θ below 30° or above 150°. The average bond length of Boltz-1 and BioEmu2 with the default FK steering is comparable to that of benzene (Figure S1). FF steering improves both the bond length and the geometry of cyclohexane, turning an otherwise flat ring into a chair, regardless of the force field or the engine. Conformer populations were taken from 100 samples per condition (5 predictions × 20 samples). For the MD reference (black curves), 300 frames from 30 ns were used. All BioEmu2 runs used the equilibration mode.

Because the approach alters only the energy and the dynamics of the sampler, it requires no retraining and transfers to other co-folding models, offering a route to restoring physical and chemical sensitivity to co-folding without changing the learned weights. Particularly, MMFF is already implemented in RDKit, which is an essential package for most if not all co-folding models, therefore not requiring an additional package to use the FF steering.

## RESULTS

To compare the default FK steering with FF steering on ring conformations, cyclohexane, benzene, methylcyclohexane and cyclopentane were predicted with Boltz and BioEmu2. For benzene, every model returned a geometry close to the ideal, with the correct bond length and near-zero ring puckering, with or without FF steering (Figure S1). For cyclohexane, by contrast, no model under the default FK steering produced a chair (Figure 1B). Boltz-1 and BioEmu2 in particular returned a flat molecule whose bond length was close to that of benzene (∼1.39 Å) rather than of cyclohexane (∼1.54 Å). Strikingly, the distributions of bond length, ring puckering and Cremer–Pople^22^ θ were all similar between benzene and cyclohexane for these two models, which raises the question of whether they distinguish the two molecules at all. Beyond being incorrect, this is a practical problem, compounded by the fact that the current models write CIF or PDB, which carry no bond orders. If such a structure enters a downstream workflow such as system preparation, it will be read as benzene rather than cyclohexane, because that software infers topology and hybridization from geometry in bond-order-free files. This undesired virtual alchemy should be avoided.

Boltz-2 was marginally better than Boltz-1 and BioEmu2: its predicted cyclohexane has a bond length of ∼1.47 Å, and is therefore closer to cyclohexane (∼1.54 Å) than to benzene (∼1.39 Å). Boltz-2 also gives higher ring puckering than Boltz-1 and BioEmu2, and its distributions of bond length and ring puckering differ between benzene (Figure S1) and cyclohexane (Figure 1B), which suggests that it does treat the two molecules differently. Even so, its bond lengths and puckering amplitudes still fall short, and none of its structures qualified as a chair. FF steering rescues this degeneracy between cyclohexane and benzene and brings both the bond length and the ring puckering close to the MD reference (Figure 1B, second and third columns). Importantly, every structure produced was a chair, the state favored over boat and twist-boat. The result was independent of the ligand force field and of the deep learning model, showing that the approach is robust and transferable, particularly in correcting hybridization-related errors. The same conclusion holds for methylcyclohexane and cyclopentane (Figure S1): without FF steering both were produced as flat rings, and with it the predicted structures follow the conformational distribution obtained from MD. These examples show that FF steering recovers the hybridization-dependent ligand conformation that the current FK steering, built on basic physicality terms, cannot.

Next, I hypothesized that FF steering also helps build a tautomer-dependent ligand geometry. Tautomers are structural isomers that interconvert readily and therefore usually coexist in solution at room temperature. Acetylacetone has two such states, keto and enol, with keto the more dominant in water and enol more popular in gas. Their torsional preferences are opposite: in the keto form the two oxygen atoms repel each other, whereas in the enol form the hydroxyl group donates a hydrogen bond to the carbonyl. The MD simulations sample this opposite profile, with peaks on opposite sides (Figure 2A). Under the default FK steering, however, Boltz-2 and BioEmu2 predict both forms at the torsion preferred by the enol form. Boltz-1 showed no strong preference for either, and its structures were broadly distributed over torsion space. FF steering biases the torsion toward 0° for the enol form, which BioEmu2 and Boltz-2 get right already without the FF steering, and it narrows the broad Boltz-1 distribution onto the preferred torsion. For the keto form (Figure 2A, second row), FF steering is better than the default FK steering but not sufficient: it reduces the population at the most unfavorable torsion without abolishing it. To test whether longer Langevin dynamics resolves this (Figure 2A, third row), 100 Langevin steps were used in place of the default 20, which is the default for all FF steering, as 20 steepest descent steps are for the default FK steering. The longer run improved the torsional profile and brought the population at 0° close to zero. Ligand FF therefore increases conformational sensitivity to tautomeric state, and longer Langevin dynamics gives more weight to the force field than to the model prior. As a further benefit, FF steering improves the bond length distribution (Figure S1), as it did for the rings above. The C4–O6 bond is more stretched under MMFF than under GAFF2 steering, because the MMFF bond energy minimum lies at 1.373 Å and the GAFF2 minimum at 1.339 Å, showing the FF-dependent behavior.

**Figure 2.**
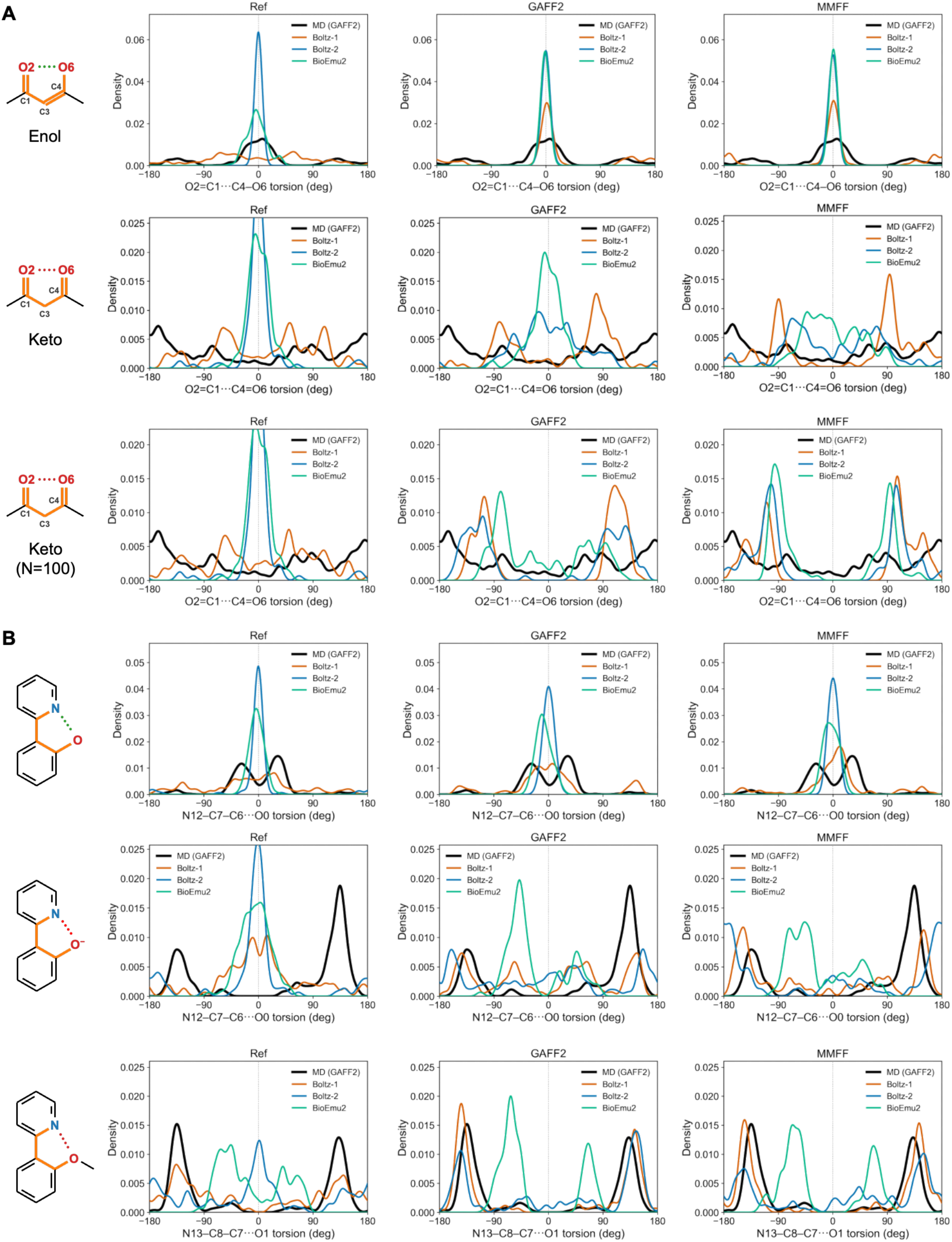
Protonation- and tautomer-dependent ligand conformations. (A) Torsion distributions of the enol and keto tautomers of acetylacetone. (B) Torsion distributions of pyridylphenol (top), pyridylphenolate (middle) and methoxyphenylpyridine (bottom). All panels used the default 20 Langevin dynamics steps, except the bottom row of A, which used 100.

The improved sensitivity to tautomeric state under FF steering led me to ask whether the same would hold for protomeric state. To test this, pyridylphenol was predicted. At pH 7 its major protomer is neutral, an intramolecular hydrogen bond forms between the nitrogen and the oxygen, and the syn torsion is preferred. At high pH the hydroxyl group is deprotonated, and the interaction between the nitrogen and the negatively charged oxygen becomes repulsive. The MD data show the population peak shifting from syn to anti (Figure 2B). For the neutral form, both the default FK steering and FF steering gave the syn form. For the charged form, however, the default FK steering still produced a syn ensemble, which is the most disfavored conformation. FF steering strongly reduces the population at syn and biases the torsion toward anti. The most dramatic case was Boltz-2: it has the narrowest peak at a torsion of 0° under the default FK steering, and FF steering moves that population to the anti configuration. Methoxyphenylpyridine (Figure 2B, bottom row), which carries a methoxy group in place of the hydroxyl, was predicted as well. The hydroxyl favors syn (Figure 2B, top row), but adding one carbon to the oxygen removes the hydrogen bond donor, and the molecule then prefers anti, as pyridylphenolate does. Here too FF steering gives a more reasonable torsional profile than FK steering. The remaining molecules are shown in Figure S1.

Finally, to test the FF steering in a protein-ligand co-folding context, I compiled a list of FDA-approved kinase inhibitors for cancer therapy. Fifty-two of them are reversible inhibitors binding to the orthosteric pocket with a structure resolved with their protein target. For each drug, the target protein was co-folded with two ligand inputs. The real input was the drug itself. The fake input was the same molecule with every aromatic ring saturated (Figure 3A). This change destroys the complementarity of the ligand to the kinase orthosteric pocket, in both shape and chemistry. The nitrogen atoms of the aromatic rings are hydrogen bond acceptors, and saturating the ring turns them into donors. The saturated ligand also no longer fits, because the orthosteric pocket requires a flat core. While these were not experimentally measured, it is likely that such change significantly worsens binding affinity if not abolishes ligand binding completely. The two inputs have the same heavy-atom skeleton, so a pose predicted from either can be measured against the same crystal ligand. Imatinib is shown as an example (Figure 3A). Four of its five rings are aromatic in the drug; its N-methylpiperazine is already saturated and is left untouched.

**Figure 3.**
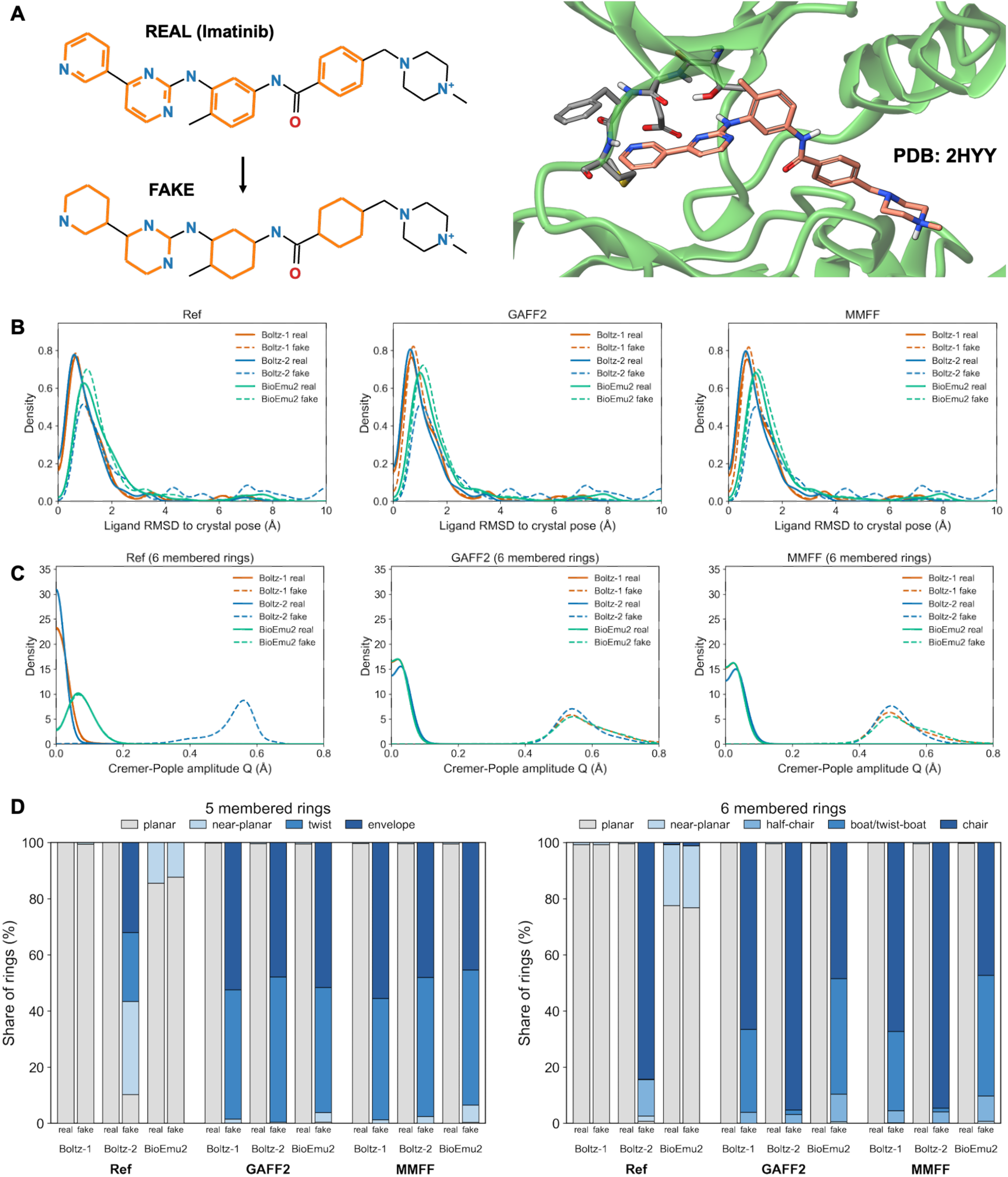
Kinase inhibitor set. (A) The real and the fake SMILES. Every ring that is aromatic in the drug (orange) was saturated in the fake input. Imatinib is shown, with its complex with the Abl kinase domain on the right (PDB: 2HYY). (B) Ligand RMSD to the crystal pose, measured in place after Cα superposition, for the three steering arms. Boltz-1 and BioEmu2 give the same distribution from either input, and the FF steering does not change this; only Boltz-2 separates the two. (C) Cremer–Pople amplitude Q of the six-membered rings that change between the two inputs. (D) Conformer populations of the rings that change, five-membered on the left and six-membered on the right. The FF steering removes the flat population of the fake input in both ring sizes and leaves the real input flat; a ring is planar below a Cremer–Pople amplitude of 0.10 Å and near-planar between 0.10 and 0.30 Å. Rings already saturated in the drug are excluded from C and D.

The two inputs gave almost the same pose in Boltz-1 and BioEmu2 (Figure 3B). After alignment on the protein Cα atoms against the crystal protein, the ligand RMSD was measured against the crystal ligand. For Boltz-1 and BioEmu2 the RMSD distribution was the same from the drug and from the adversarial SMILES, which again raises the question of whether they distinguish the two inputs at all just like the small molecule set. Both models therefore reproduce the experimental pose from an input that likely does not bind. Boltz-2 behaved differently. Its distribution shifted markedly, as shown in ligand RMSD. The FF steering did not change any of this. Therefore, pose discrimination, where it exists, is a property of Boltz-2 rather than of the FF steering.

The ring geometry and conformation, however, were improved with the FF steering. Only rings that are aromatic in the real drug and saturated in the fake one were analyzed. Boltz-1 and BioEmu2 returned the saturated rings as flat rings (Figure 3C). Their six-membered rings sat at a Cremer–Pople amplitude Q of 0.022 Å and 0.081 Å, the same as the aromatic rings of the drug itself, and almost every ring was planar or near-planar (Figure 3D). The five-membered rings behaved the same way. These two models therefore ignore the saturation written in the SMILES, exactly as they did for cyclohexane. Boltz-2 was much better. It puckered the saturated six-membered rings to 0.522 Å and returned 84% of them as chairs with no force field at all, although 43% of its five-membered rings were still flat. The FF steering restored the hybridization dependence that Boltz-1 and BioEmu2 lacked. Under GAFF2 or MMFF their saturated six-membered rings puckered to 0.51–0.58 Å, the flat population collapsed, and most rings became non-planar. The five-membered rings split between envelope and twist. The FF steering helped Boltz-2 as well, but only marginally: its chair fraction rose from 84% to 95% and the residual flat population disappeared. In every model and every arm the aromatic rings of the drug stayed flat, so the steering corrects the ring that should change and leaves the ring that should not.

## DISCUSSION

Deep learning models for co-folding have become a solution to one of the most challenging problems in structural biology, and they are already making a significant impact on drug discovery. From minimal inputs they predict protein-ligand complex structures at scale. Their scalability has been widely appreciated, but their accuracy remains to be improved. Criticisms include poor generalization to unseen data, overfitting to the training set, and a lack of physics.^16,17^ Boltz-1x and later models introduced Boltz-steering and related schemes, which combine FK sampling with basic physical terms. These are meant to avoid unphysical structures with clashing atoms, and to prevent a molecule whose stereochemistry differs from that of the specified ligand SMILES. The approach removes undesired structures effectively and produces more physically sound ones, but the improvement is limited and it integrates no higher level of physics. As shown in this study, cyclohexane, methylcyclohexane and cyclopentane are still predicted as flat rings, with no chair for cyclohexane or methylcyclohexane and almost no envelope for cyclopentane, even with FK steering in Boltz-1, Boltz-2, and BioEmu2. The problem is amplified when the output structures feed downstream workflows, because the current models write bond-order-agnostic formats (PDB and CIF) and the receiving software then infers ligand topology and hybridization from coordinates.

Why the learned models perform so poorly on such basic compounds remains open. Aromatic rings may be overrepresented relative to saturated rings in the training set; the training structures may carry incorrect bond orders and formal charges; the models may have concluded that bond order and hybridization are unimportant properties; or the symmetry of these rings may hide the error. Whatever the cause, it seems clear that using a higher level of physics than physicality terms alone can improve model quality. I therefore parameterized ligands with an all-atom ligand force field, MMFF or GAFF2, and performed Langevin dynamics during reverse diffusion. These force fields carry not only bond and angle terms but also torsions and nonbonded and 1-4 interactions, which are far more accurate than terms written only to prevent physical overlap and chirality flips.

Incorporation of FF-level physics was a significant gain in predicting ring conformations. Cyclohexane, methylcyclohexane and cyclopentane have the correct conformation, ring puckering amplitude and bond length with the FF steering. The same gain holds inside a binding pocket. In the kinase set, Boltz-1 and BioEmu2 returned the saturated rings of the adversarial ligand as flat, and the FF steering made them pucker into chairs, envelopes and twists while leaving the aromatic rings of the real drug flat. The pose, however, did not follow. Ligand RMSD to the crystal structure was unchanged by the steering in all three models, so Boltz-1 and BioEmu2 still place the adversarial ligand where the drug binds. Only Boltz-2 separated the two inputs by pose, and it did so without any force field. However, it is worth mention that the FF steering improved the quality of the local geometry of Boltz-2, raising the percentage of chair and envelope populations and removing the flat ring percentage. Local geometry and pose location are two separate issues, and a ligand force field reaches only the first. Reaching the second would require the steering energy to see the protein as well. The present implementation parameterizes the ligand alone, and the pocket enters only through the model’s own prior and the pre-existing clash terms.

Ligand force field parameters are unique to each tautomer and protomer state. Ligands in different states therefore carry different bonded and nonbonded parameters, and the steering energy differs with them. This is why the same framework recovers the opposite torsional preferences of the keto and the enol form of acetylacetone, and of pyridylphenol and its phenolate. The sensitivity is inherited from the force field.

The degree of improvement depended on how strong the learned prior is. In case of ring conformations, it seems that the FF steering is not in competition with the data-derived denoiser, and gives the cleanest examples. In case of acetylacetone, tautomer-based ligand conformation was improved with the FF steering. Likewise, pyridylphenolate showed a better torsion distribution with the FF steering, while the predicted structures with the default FK steering populated the torsion at the highest energy state. However, this does not transfer to all molecules. Some molecules have stronger learned priors than others, and the FF steering was in competition with them. For instance, the keto form of acetylacetone showed an improvement in torsion distribution with the FF steering over the default FK steering but did not completely abolish the energetically high state with only 20 steps. It required 100 steps for the disfavored energy state to be completely removed. Tugging between the learned statistics and the explicitly imposed physics can be often expected, and overwriting the former with the latter is also not ideal. That is because a ligand binding to a protein often adopts an energetically less favorable conformation, the cost of which is repaid by the interactions it makes. Additionally, it should be noted that the FF itself is not a gold standard. For instance, GAFF2 renders an incorrect torsion preference for thienylpyridine (Figure S1). Thienylpyridine is known to have a syn preference (N-C-C-S torsion at 0 degrees) because of the sigma-hole effect. GAFF2 instead populates anti more than syn, as it treats these two atoms as electron-dense heteroatoms. Strongly biasing the conformation toward the FF would not be the correct answer in this case.

In summary, this study incorporates FF-level FK steering and shows improvement in bond lengths and in hybridization- and chemical-state-specific ligand conformation. The higher level of physics rescues the degeneracy of ring conformations that should have been hybridization dependent. Protomer- and tautomer-dependent conformations are likewise biased toward the conformations that physics predicts. The approach requires no retraining and no change in the weights, and the improvement in conformational space was independent of the model and of the force field, showing its transferability and generalizability.

## MATERIALS AND METHODS

### MD simulations

Small molecules were parameterized with GAFF2^21^ and AM1-BCC partial charges,^23^ then placed in a cubic box with 1.0 nm of padding and solvated with TIP3P water and 0.15 M NaCl. Each system was energy minimized, equilibrated for 0.1 ns in the NVT ensemble and a further 0.1 ns in the NPT ensemble, and then simulated for 30 ns of NPT production, writing a frame every 0.1 ns (300 frames per molecule), from which the distributions of the bond lengths and torsions of interest were obtained. Simulations were run with OpenMM.^24^ Van der Waals interactions were cut off at 0.9 nm with a long-range dispersion correction. Real-space Coulomb interactions were cut off at the same distance, and interactions beyond it were treated with particle-mesh Ewald electrostatics.^25^ Bonds to hydrogen atoms were constrained and water molecules were held rigid. Temperature was kept at 298 K with a Langevin middle integrator (friction coefficient 1 ps^−1^, time step 2 fs), and pressure at 1 bar with an isotropic Monte Carlo barostat applied every 25 steps.^26^

### Force field steering

A ligand conformer is created from an input SMILES with RDKit. The conformer is fully hydrogenated and parameterized with a force field for small molecules. MMFF^20^ and GAFF2^21^ force fields were implemented in Boltz and BioEmu2. MMFF94 atom typing and parameterization are performed entirely within RDKit, whereas GAFF2 parameterization uses antechamber^27^ with AM1-BCC partial charges.^23^ For both force fields, the bond stretch, angle bend, torsion, 1-4 pair, and nonbonded van der Waals and electrostatic terms were implemented. Both the van der Waals and the Coulomb potential diverge as two atoms approach each other, which destabilizes the dynamics. Each is therefore switched smoothly to a bounded form at *r* ≤ 0.5*R* for MMFF and *r* ≤ 0.7*σ* for GAFF2, subject to a floor of 0.5 Å on the switch distance; the GAFF2 Coulomb term is switched below 0.5σ rather than 0.7σ. Inside the switch distance, each potential is replaced by a parabola matched to the value and the slope of the outer form, so that energy and force remain continuous and stay finite even at coincidence.^28^ The 1-4 pair interactions use the same capped forms. The stretch-bend term of MMFF was omitted. MMFF’s out-of-plane term and GAFF2’s improper torsion term were not implemented. The complete potential equations are written in the SI appendix. Each energy term was weighted by *λ_i_* (as in Figure 1A). Each force field term carried a resampling weight of 0.1. All force field terms act only below a normalized diffusion time of t = 0.4, where t = 1 is pure noise and t = 0 the final structure. Most of the already implemented potentials to avoid stereo flips and clashes were retained on top of the newly implemented force field potentials. A complete list of potentials and their weights is listed in the SI appendix.

At each diffusion step below that threshold, 20 steps of Langevin dynamics were performed unless otherwise specified on the ligand atoms, with the gradient re-evaluated at the displaced geometry at every step. Of note, the default FK steering uses 20 steps of steepest descent. At each Langevin step, hydrogen atoms were constructed from the current heavy atom positions; only the bond length was taken from the parameterization, and no reference conformer was used. Because every hydrogen is a differentiable function of the heavy atom positions, the forces on hydrogen atoms are propagated to the heavy atoms by the chain rule, and the gradient is taken with respect to the heavy atoms alone. The temperature was set to 298 K, therefore k_B_T was 0.593 kcal/mol. The thermal kick (ℎ in Figure 1A) has its weight h = 1.25 × 10⁻³ Å² per kcal/mol. A Gaussian noise (*ξ*) for a random kick has a mean of 0 and a standard deviation of 1, drawn independently for every Cartesian coordinate of every ligand atom.

FK weights and resamples particles between diffusion steps, rather than within the Langevin dynamics. The energy it uses is the sum of the active potential energies, each scaled by its own resampling weight. It includes the force-field-derived energy terms. The number of particles per sample defaults to 3 for all force-field-derived steering. In other words, if M samples are requested, 3M particles are created, and every three particles provide a single sample. This is consistent with Boltz but not with the BioEmu2 FK sampler, which creates only M particles and uses a global resampling group size. The reference BioEmu2 runs therefore used its default setting, while the force-field-derived steering runs used three particles per sample and a resampling group size of 3, consistent with Boltz. In all runs the resampling interval was 3 and the resampling lambda was 4, which are the default Boltz and BioEmu2 values. The data reported for BioEmu2 were obtained with the equilibration mode.

### Ring puckering analysis

Ring conformations were analyzed with the Cremer–Pople puckering method,^22^ which gives the puckering amplitude Q, the polar angle θ and the phase φ. A ring of either size is counted as planar when Q < 0.10 Å and as near-planar when 0.10 Å ≤ Q < 0.30 Å; below 0.30 Å neither θ nor φ is interpreted. Above that amplitude, a six-membered ring is a chair if θ lies in [0°, 30°] or [150°, 180°], a boat or twist-boat if θ lies in [60°, 120°], and a half-chair otherwise. A five-membered ring has only two puckering degrees of freedom and therefore no alternating mode; it is an envelope when φ lies within 9° of a multiple of 36° and a twist otherwise.

### Kinase inhibitors

A comprehensive list of FDA-approved small molecule kinase inhibitors was created based on the National Cancer Institute’s drug list (www.cancer.gov/about-cancer/treatment/drugs; last updated 15 November 2026). The list contains 74 drugs, of which 66 have been resolved in complex with their target kinase. These 66 structures were prepared with Schrödinger PrepWizard. Phosphorylated residues were reverted to their canonical counterparts, and the ATP analogues AMP-PCP and AMP-PNP were converted to ATP. Dacomitinib (PDB: 4I24) and sunitinib (PDB: 3G0E) lack the piperidine ring and the diethylaminoethyl tail, respectively, in their deposited structures; both were rebuilt manually. The deposited structure for ripretinib (PDB: 6MOB) contains a chloro analogue, and one chlorine atom was manually converted to bromine to represent ripretinib. Fostamatinib is a prodrug whose phosphate group is cleaved in vivo, so its active form (PDB: 3FQS) was used for co-folding. Of the 66 structures, the 52 that correspond to reversible inhibitors were carried forward to co-folding; covalent inhibitors and allosteric inhibitors were excluded.

For each drug, the target sequence was taken from its prepped structure and co-folded with two ligand inputs: the real SMILES and a fake SMILES in which every aromatic ring was saturated. Both SMILES were read from the prepared complex rather than from the Chemical Component Dictionary, so that the protonation state used in co-folding is the one in the prepared structure. Five predictions of 20 samples each were run per drug, engine, steering arm. Ligand RMSD was measured in place after superposing the predicted complex onto the crystal structure on Cα atoms, and was corrected for ligand symmetry. For the ring analysis, only the rings aromatic in the real drug and the corresponding atoms of the fake ligand were taken.

## Data Availability

The source codes of Boltz and BioEmu2 with the FF steering are available at my group GitHub as forks: github.com/SiyoungKimLab/Boltz and github.com/SiyoungKimLab/BioEmu2. The curated kinase inhibitor list and the prepped, cleaned kinase-drug structures are available at: github.com/SiyoungKimLab/KinaseInhibitors. Potentials and weights of force field terms are included in the SI Appendix. The small molecule results are included in Figure S1.

## ACKNOWLEDGMENTS

I thank the Borch Department of Medicinal Chemistry and Molecular Pharmacology (BMCMP) for startup funding.

## Supporting Information

### Command lines

Boltz and BioEmu2 with ligand force fields are available in the following repositories.

github.com/SiyoungKimLab/Boltz and github.com/SiyoungKimLab/BioEmu2

Force-field steering was invoked with the following command lines.

boltz predict IN.yaml --model {boltz1,boltz2} --output_format mae --sampler {mmff,gaff2} bioemu2 sample-equilibrium --system IN.yaml --mae --sampler {mmff,gaff2}

The reference runs used the default Feynman–Kac (FK) steering, invoked as follows.

boltz predict IN.yaml --model {boltz1,boltz2} --output_format mae --use_potentials bioemu2 sample-equilibrium --system IN.yaml --mae --sampler edm_fk

### Potentials

The table below summarizes the potentials, their guidance weights, and the time at which each is turned on. N/A means the term is not implemented in that engine, while N/U means it is implemented and was available to the run but was not applied in that configuration. Terms added in this work are shown in orange. MMFF and GAFF2 have out-of-plane bending and improper potentials, respectively. These terms were not included because all three models have PlanarBondPotential and they may cause numerical instability. MMFF also defines a stretch–bend cross term, which was not used in force-field steering because of its minor contribution and its numerical instability.

|  | Boltz + FK | Boltz + FF | BioEmu2 + FK | BioEmu2 + FF |
|---|---|---|---|---|
| SymmetricChainCOMPotential | 0.5, 1 | 0.5, 1 | 0.5, 1 | 0.5, 1 |
| InterChainVDWOverlapPotential | 0.125, 0.4 | 0.125, 0.4 | 0.125, 0.4 | 0.125, 0.4 |
| IntraChainVDWOverlapPotential | N/A | N/A | 0.125, 0.4 | 0.125, 0.4 |
| PolymerLocalClashPotential | N/A | N/A | 0.125, 0.4 | 0.125, 0.4 |
| PoseBustersPotential | 0.01, 1 | 0.01, 1 | 0.1, 1 | 0.1, 1 |
| ChiralAtomPotential | 0.1, 1 | 0.1, 1 | 0.2, 1 | 0.2, 1 |
| StereoBondPotential | 0.05, 1 | 0.05, 1 | 0.1, 1 | 0.1, 1 |
| PlanarBondPotential | 0.05, 1 | 0.05, 1 | 0.1, 1 | 0.1, 1 |
| ConnectionsPotential | 0.15, 1 | 0.15, 1 | N/A | N/A |
| ContactPotential | N/U | N/U | N/A | N/A |
| TemplateReferencePotential | N/U | N/U | N/A | N/A |
| BondLengthPotential | N/A | N/A | 0.05, 1 | N/U |
| BondAnglePotential | N/A | N/A | 0.05, 1 | N/U |
| FFBondPotential* | N/U | 2.5e-4, 0.4 | N/U | 2.5e-4, 0.4 |
| FFAnglePotential* | N/U | 2.5e-4, 0.4 | N/U | 2.5e-4, 0.4 |
| FFTorsionPotential | N/U | 1.25e-3, 0.4 | N/U | 1.25e-3, 0.4 |
| FF14Potential* | N/U | 1.25e-3, 0.4 | N/U | 1.25e-3, 0.4 |
| FFNonbondedPotential* | N/U | 1.25e-3, 0.4 | N/U | 1.25e-3, 0.4 |

\*Modified potential forms. The modified bond and GAFF2 angle terms are quadratic near the reference value and linear beyond it, which bounds the force. Both the 1-4 and the nonbonded interactions diverge as the interatomic distance approaches zero; capping was therefore applied for numerical stability.

### GAFF2 Potential Forms

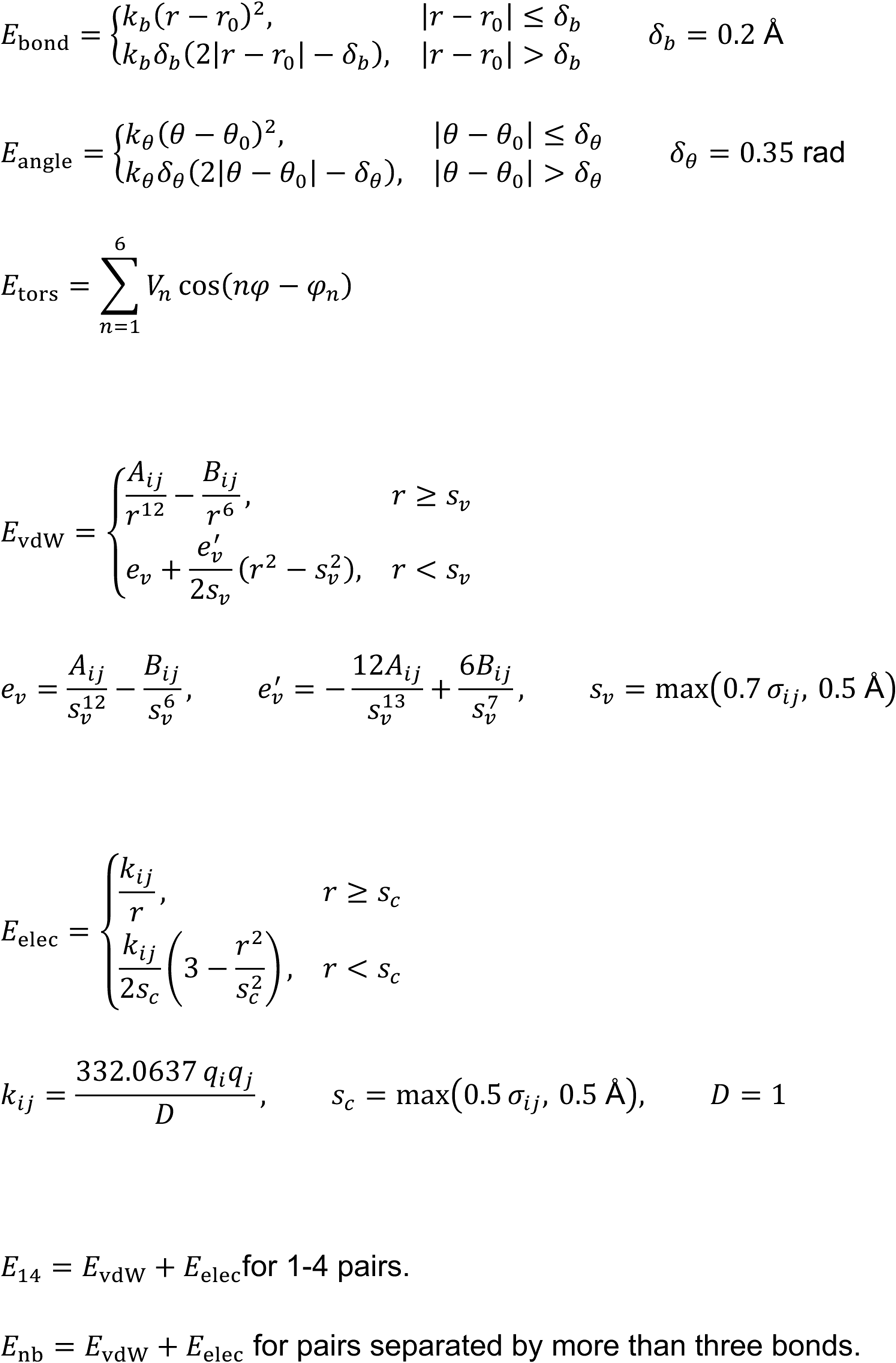

### MMFF94 Potential Forms

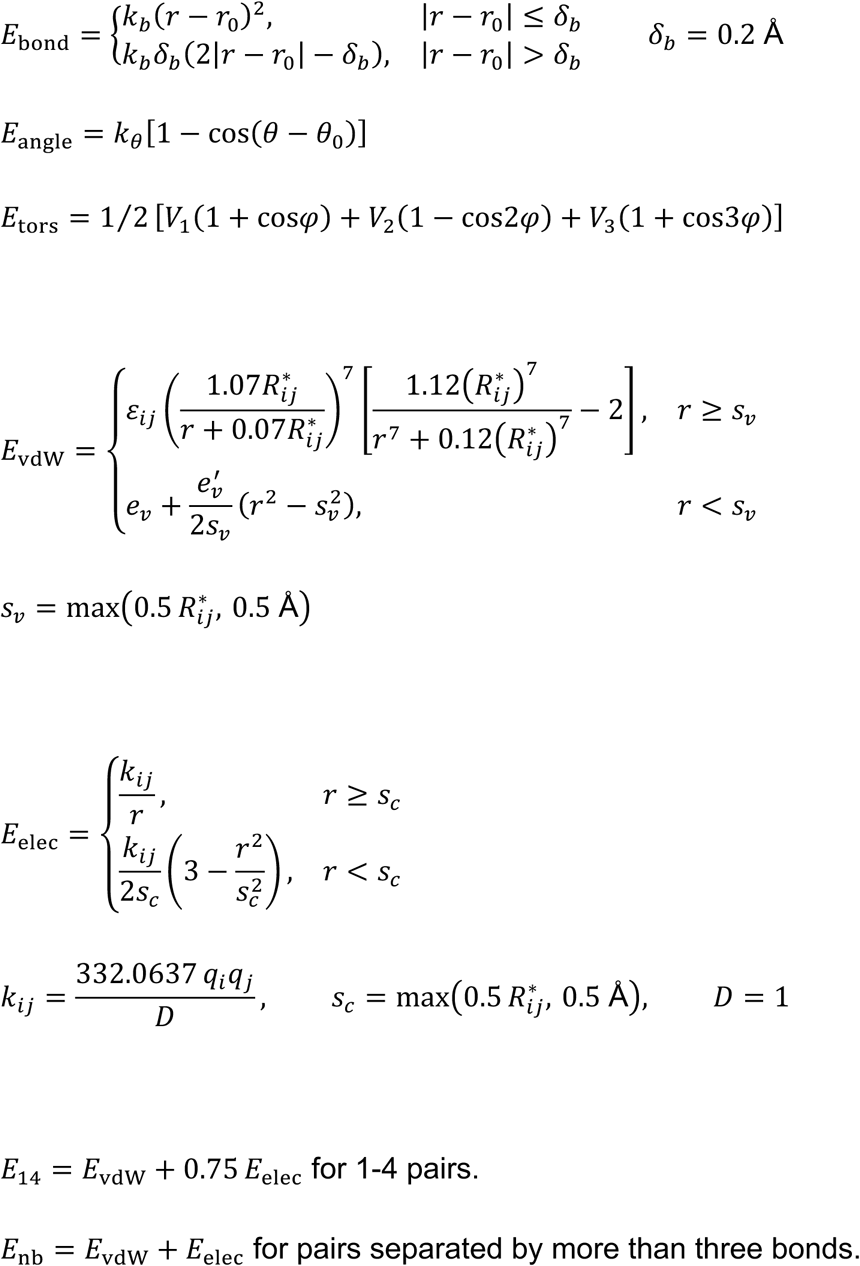

**Figure S1.**
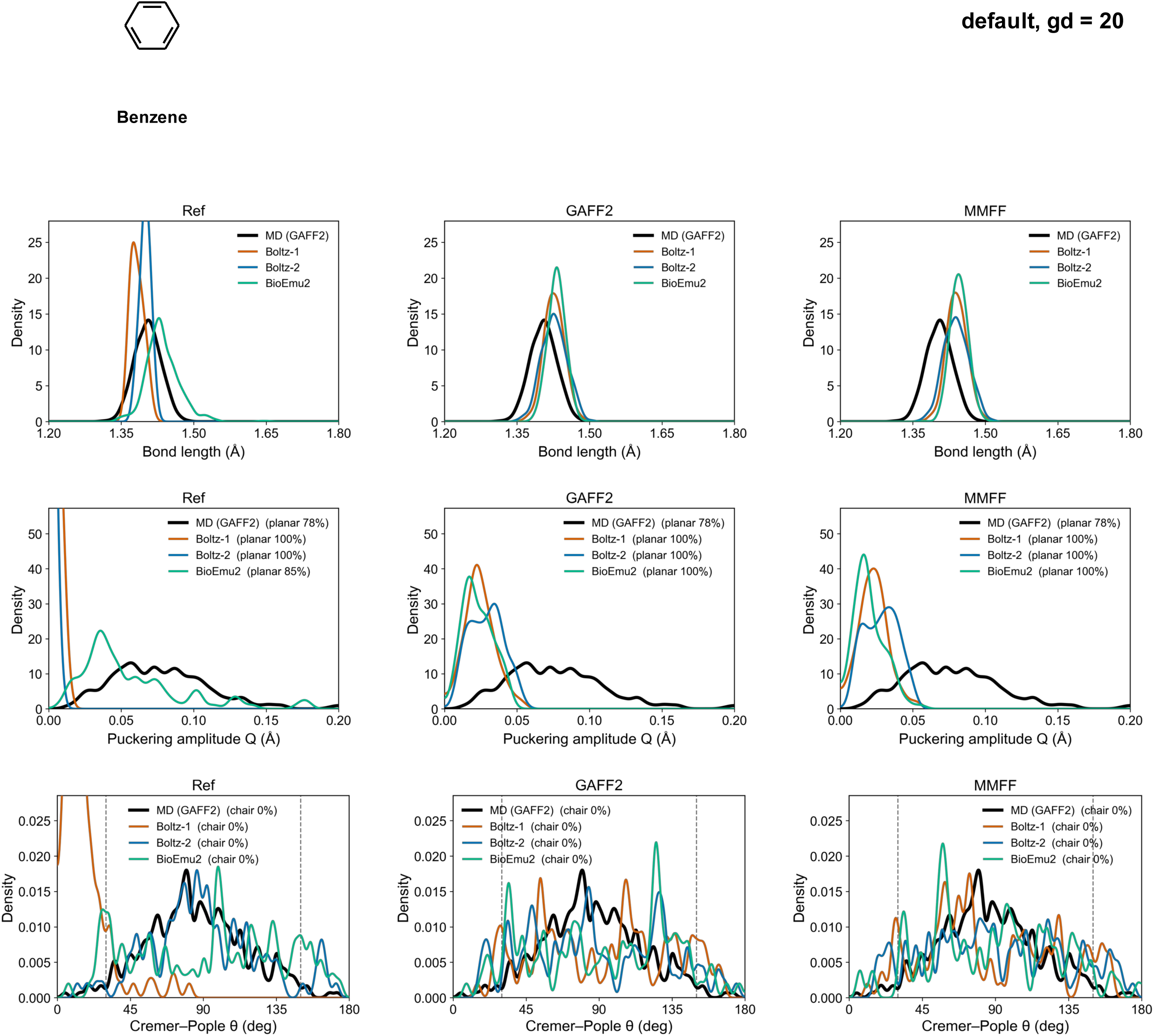
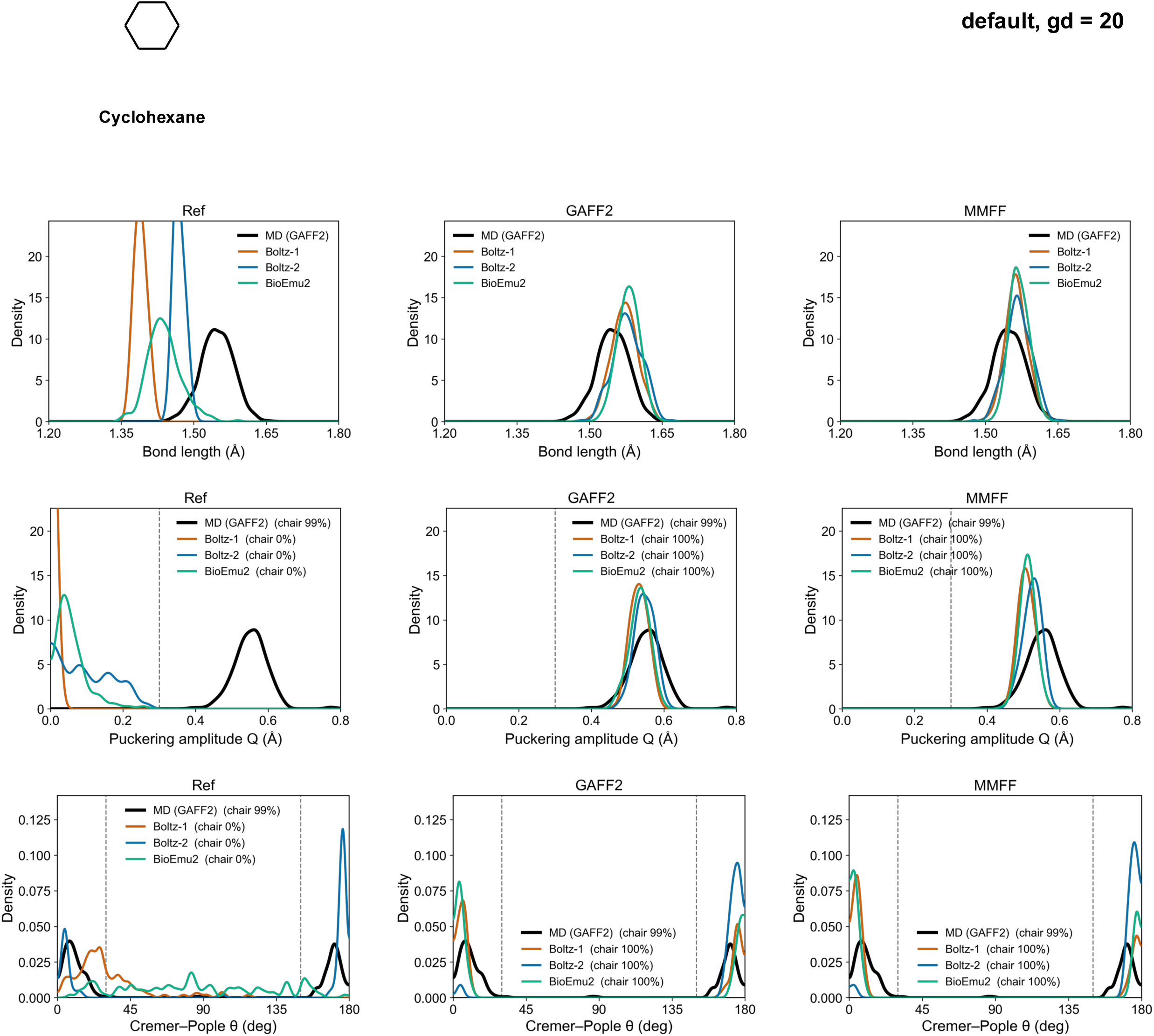
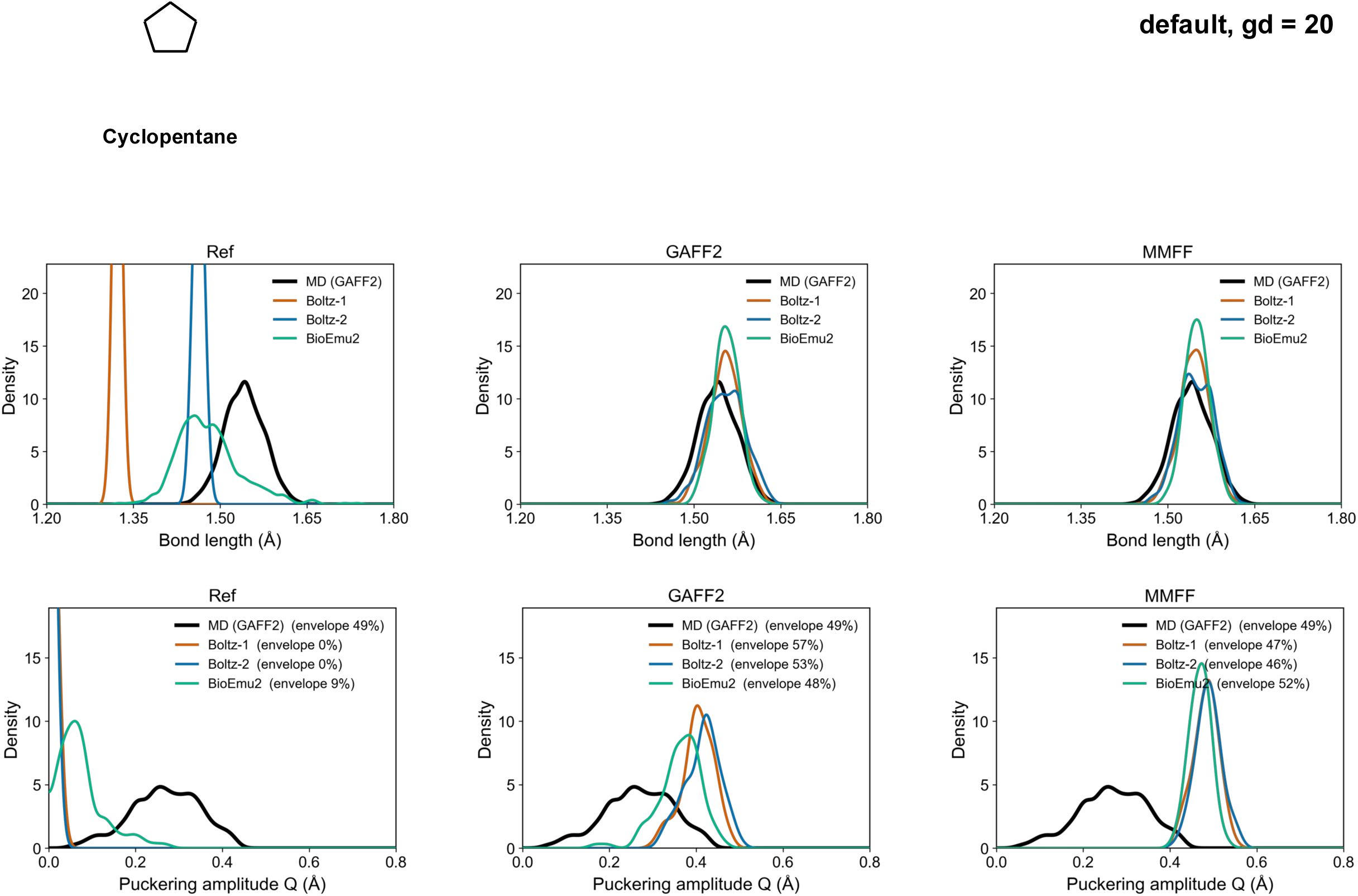
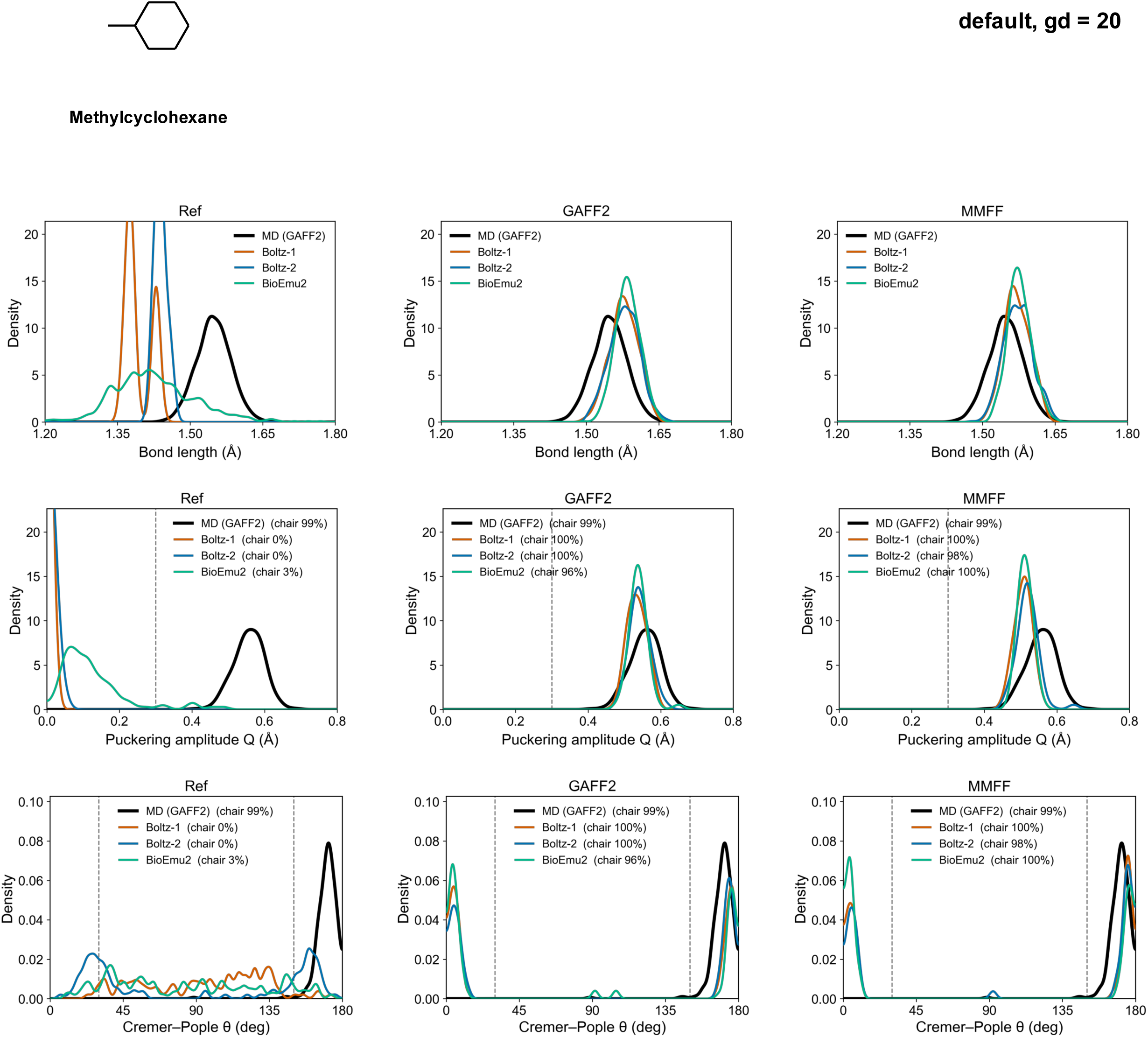
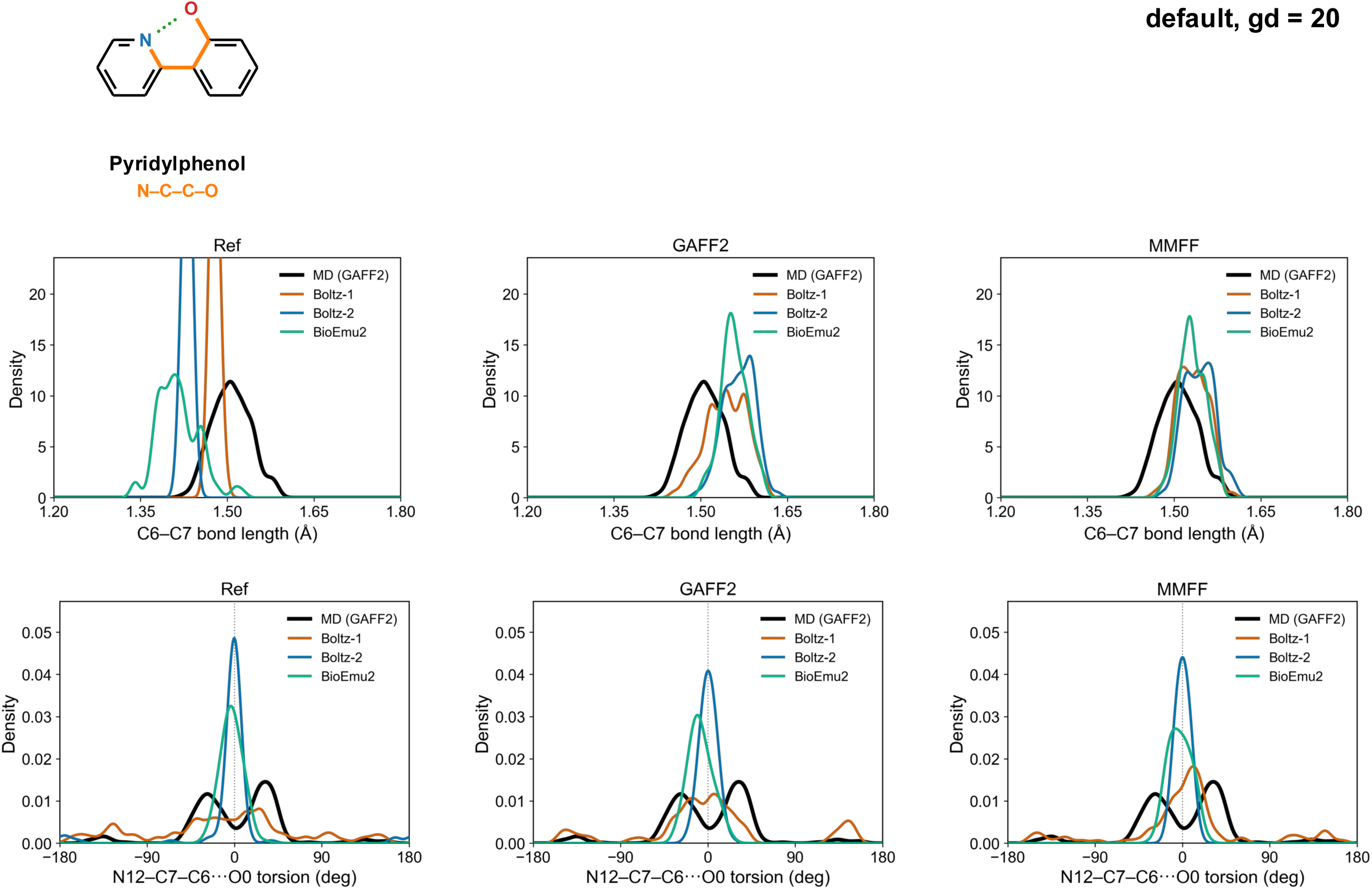
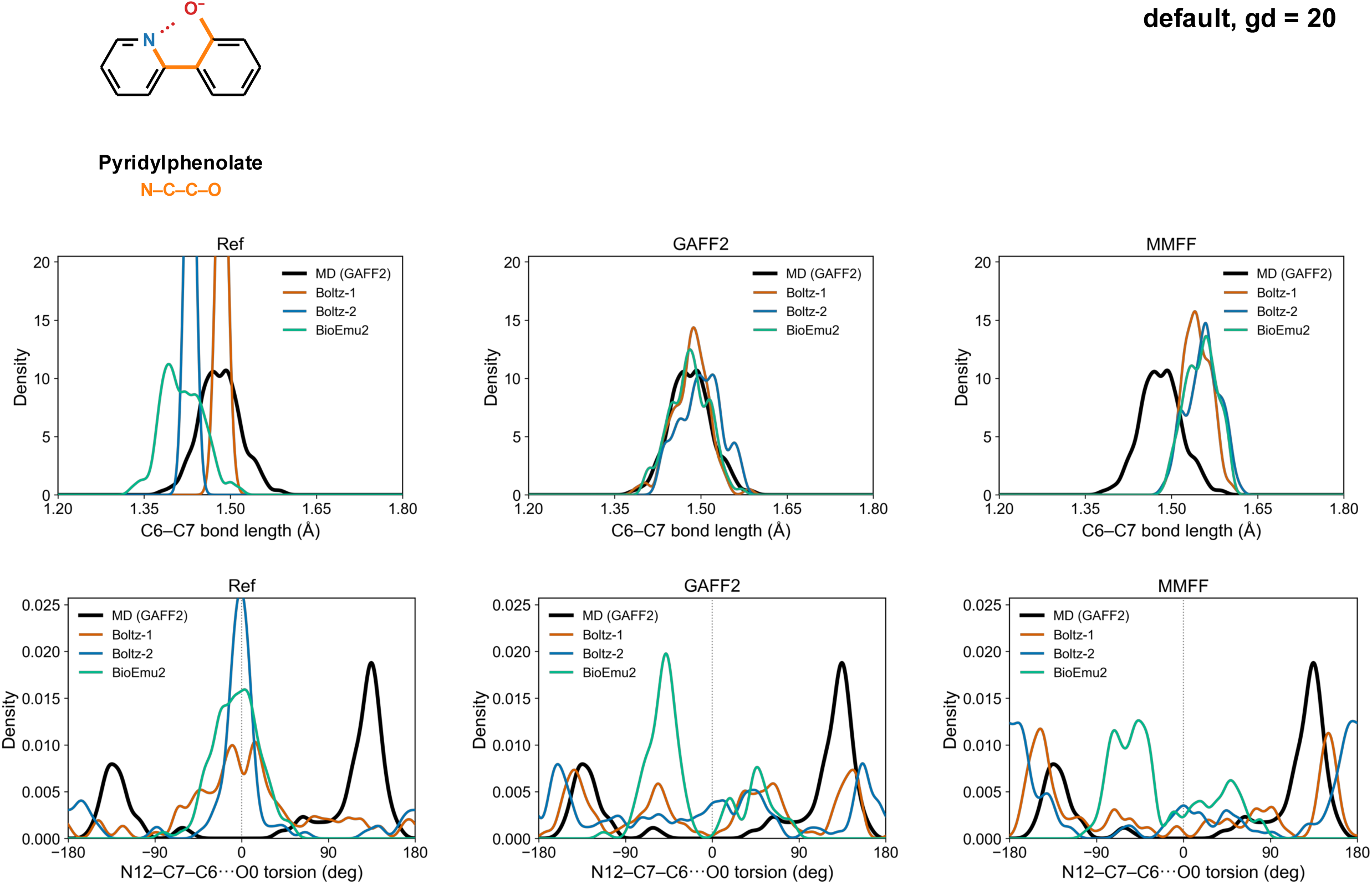
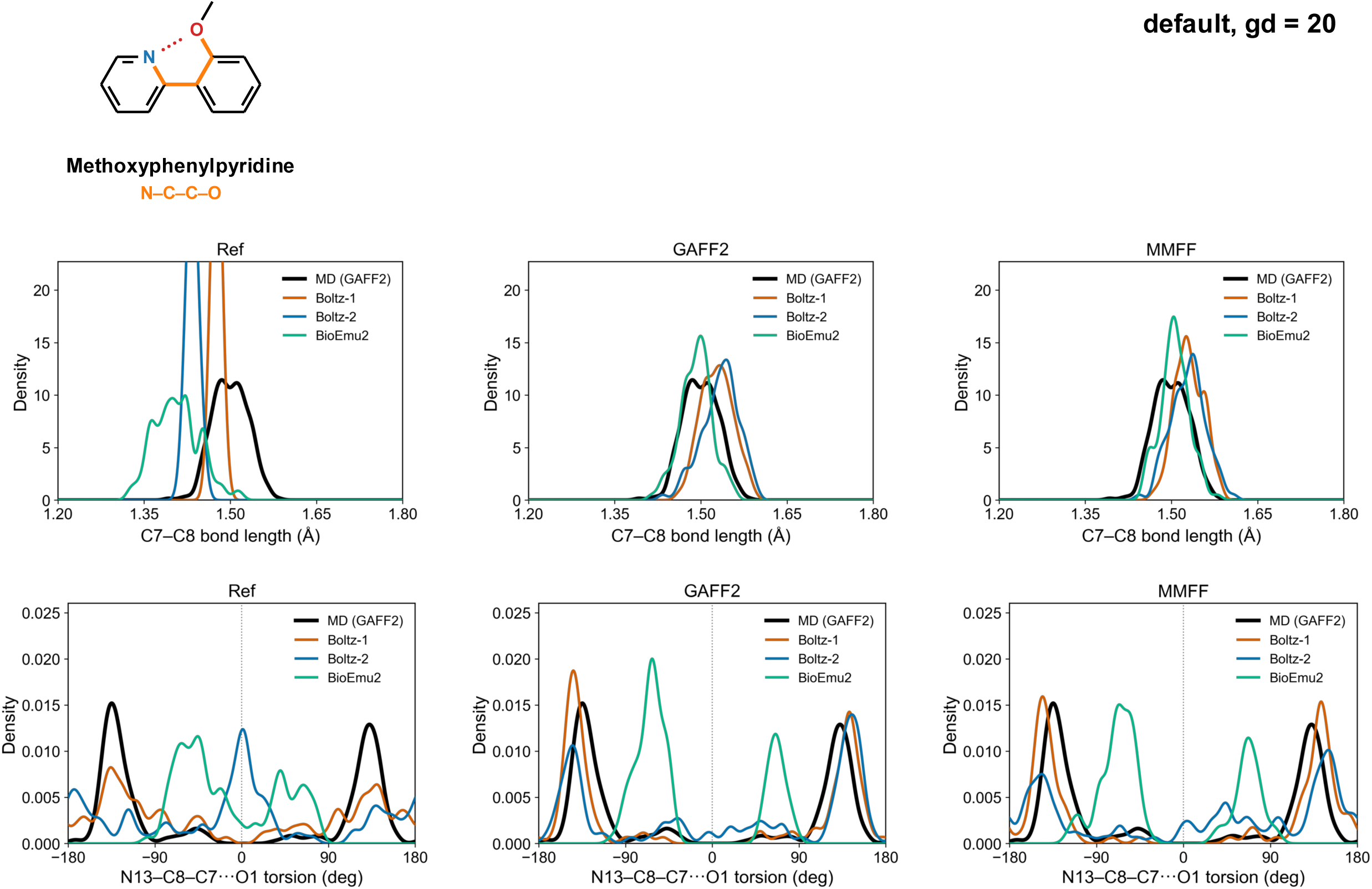
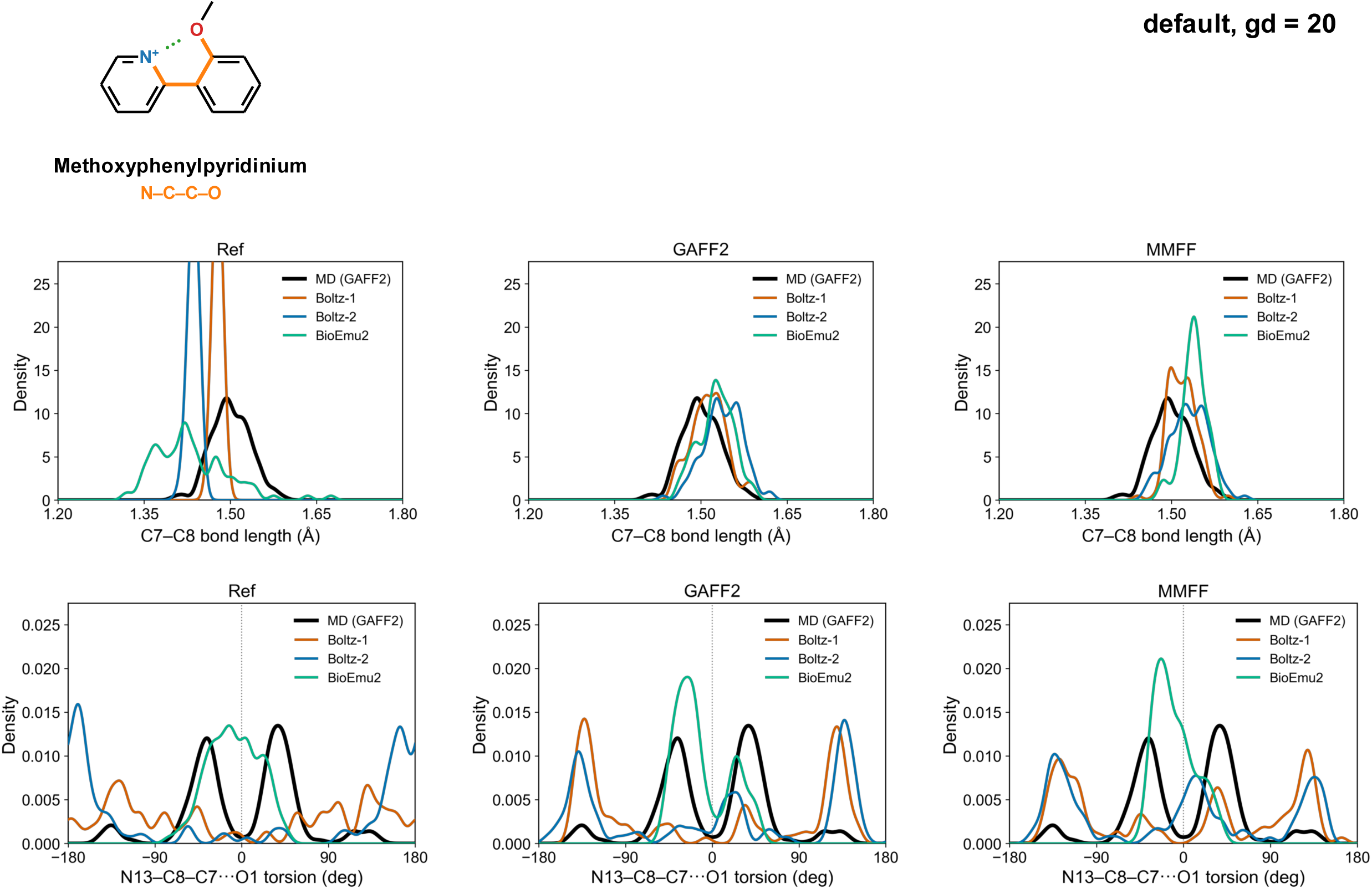
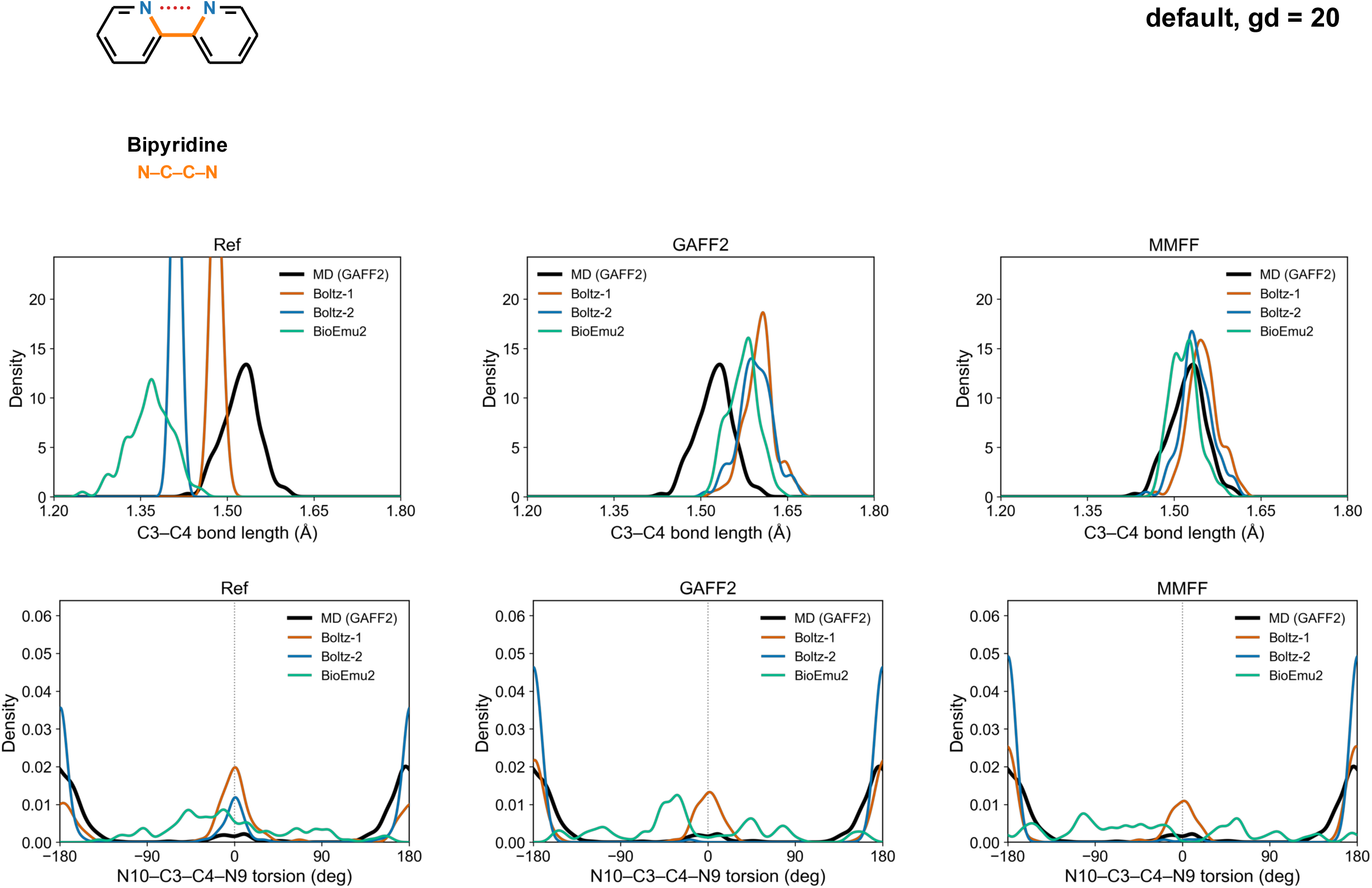
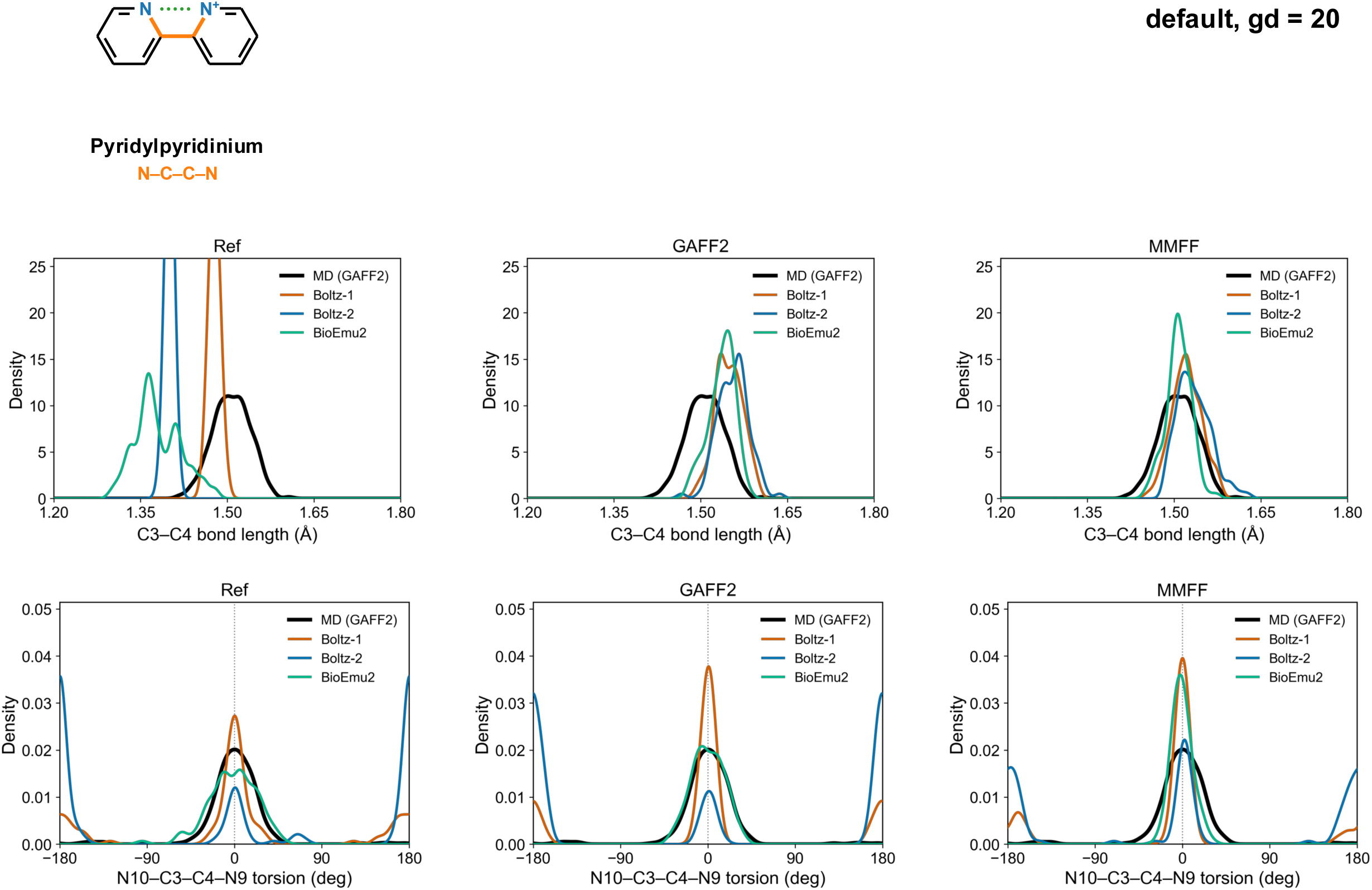
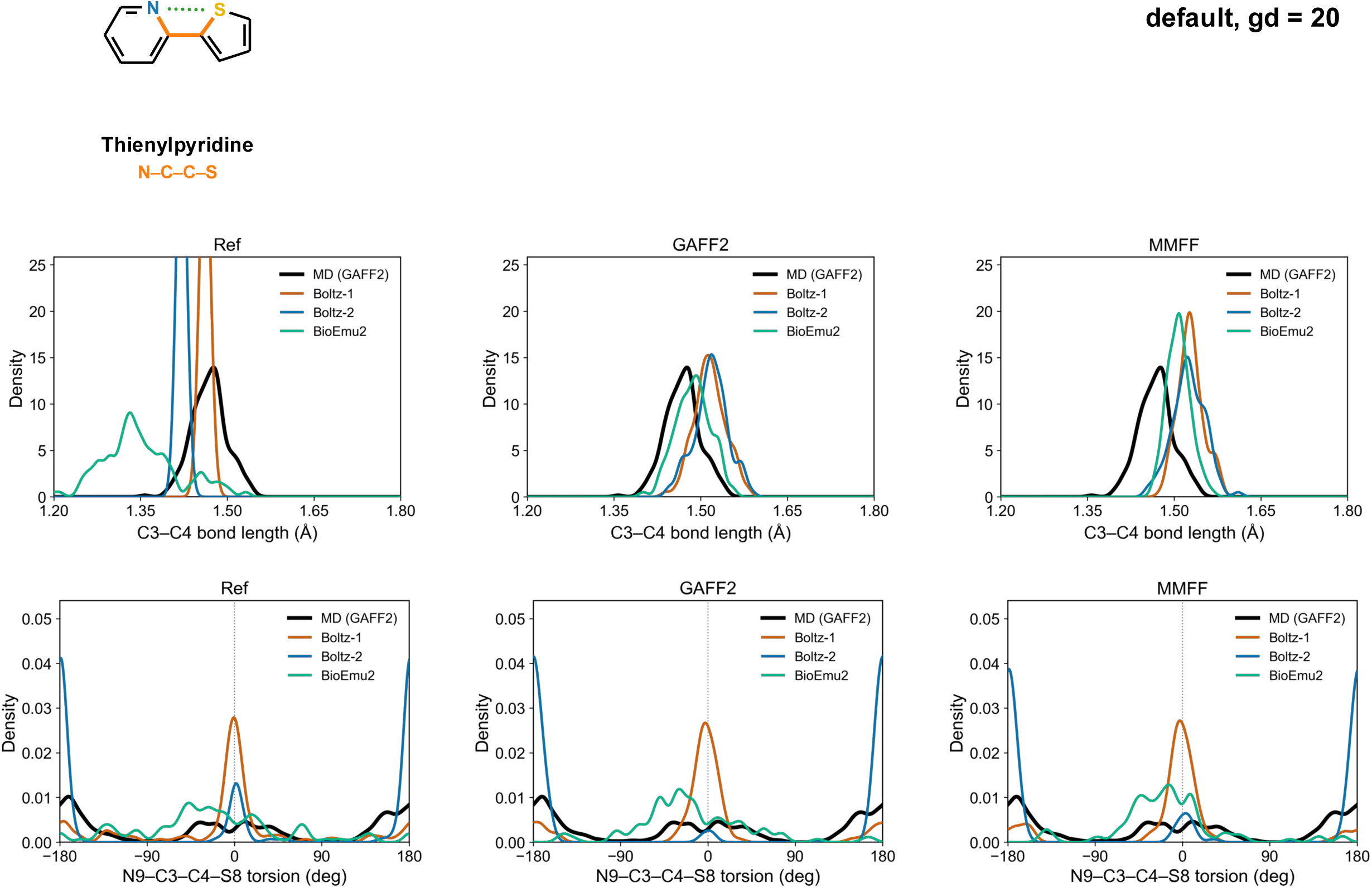
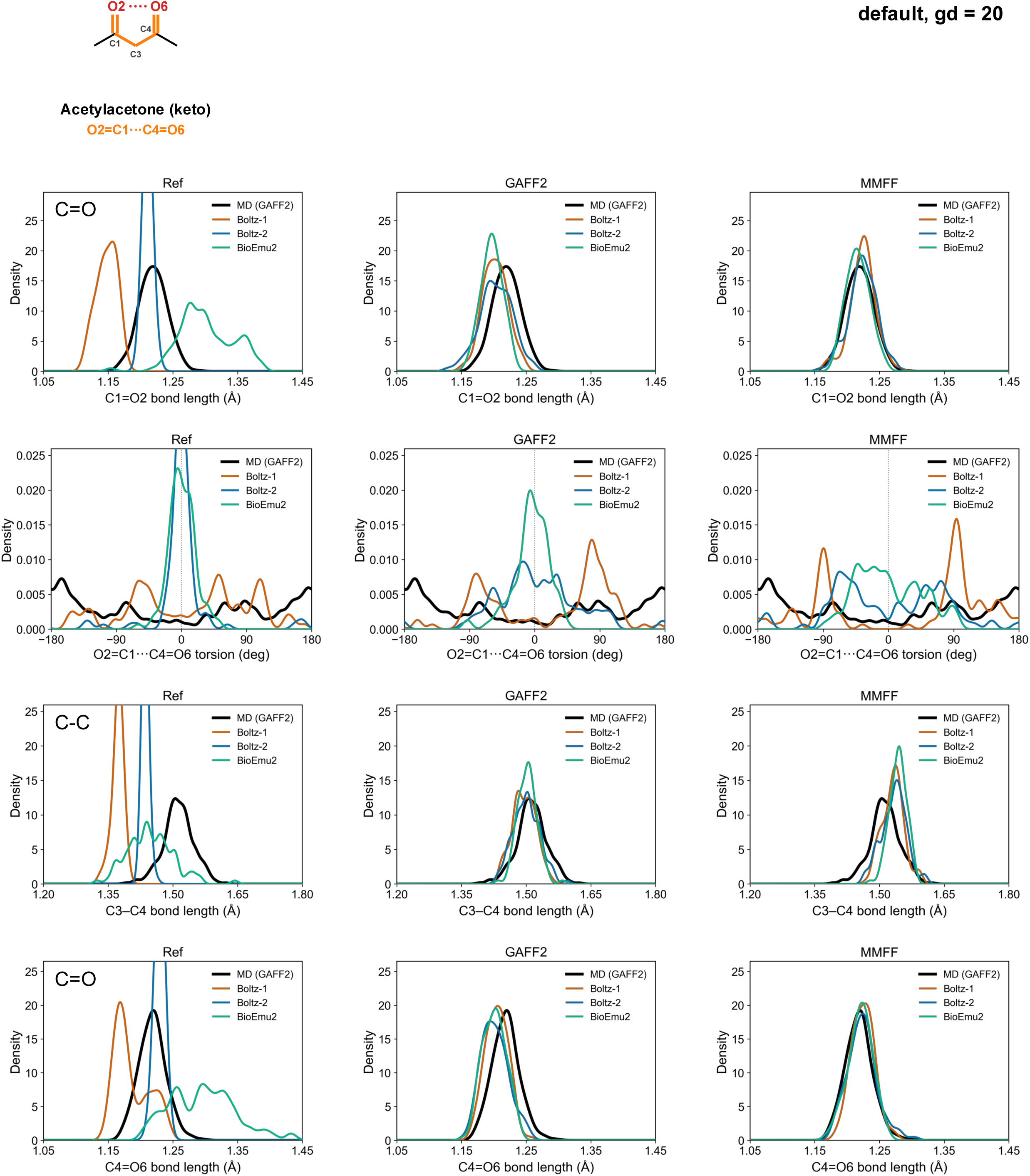
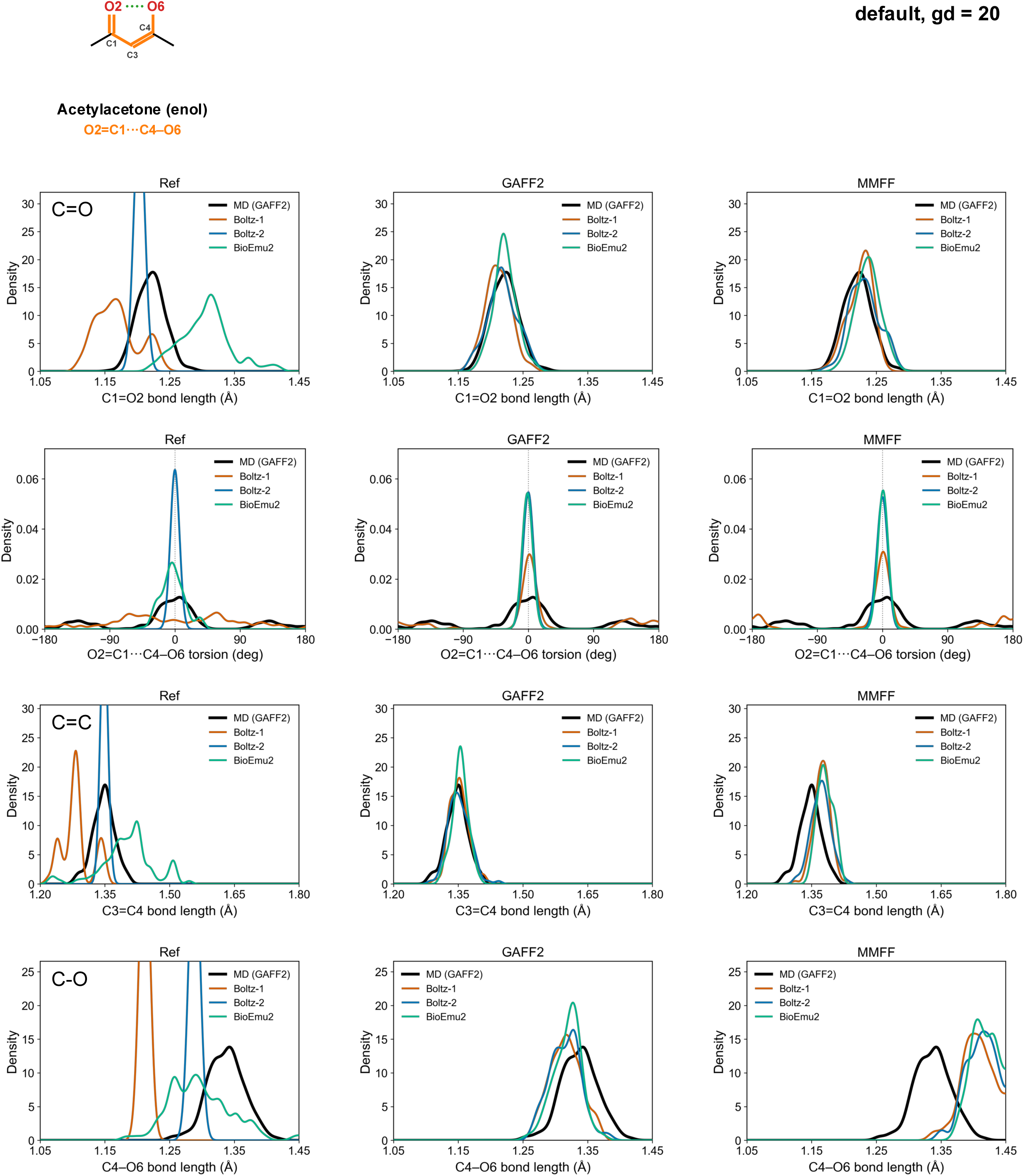
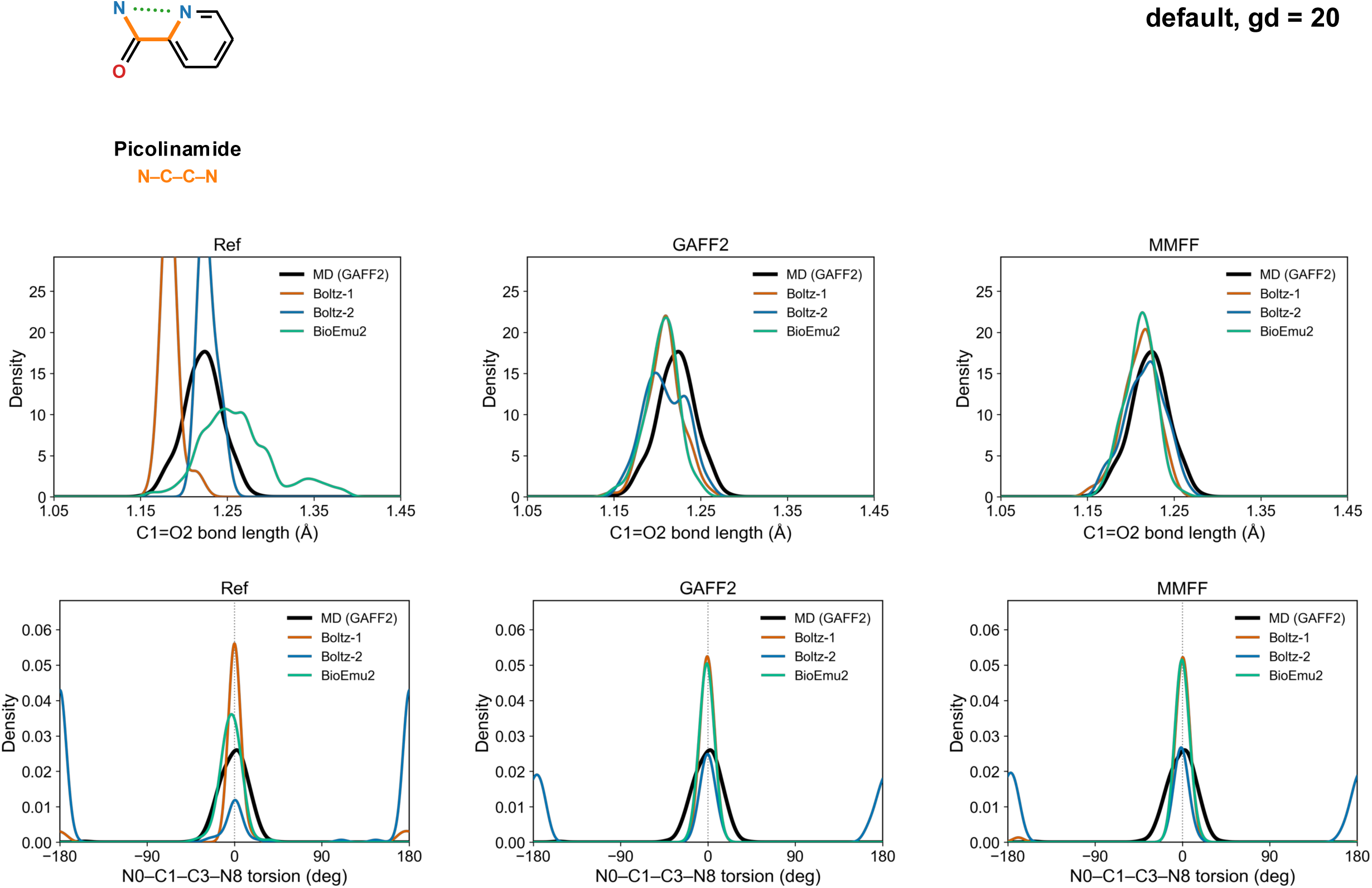
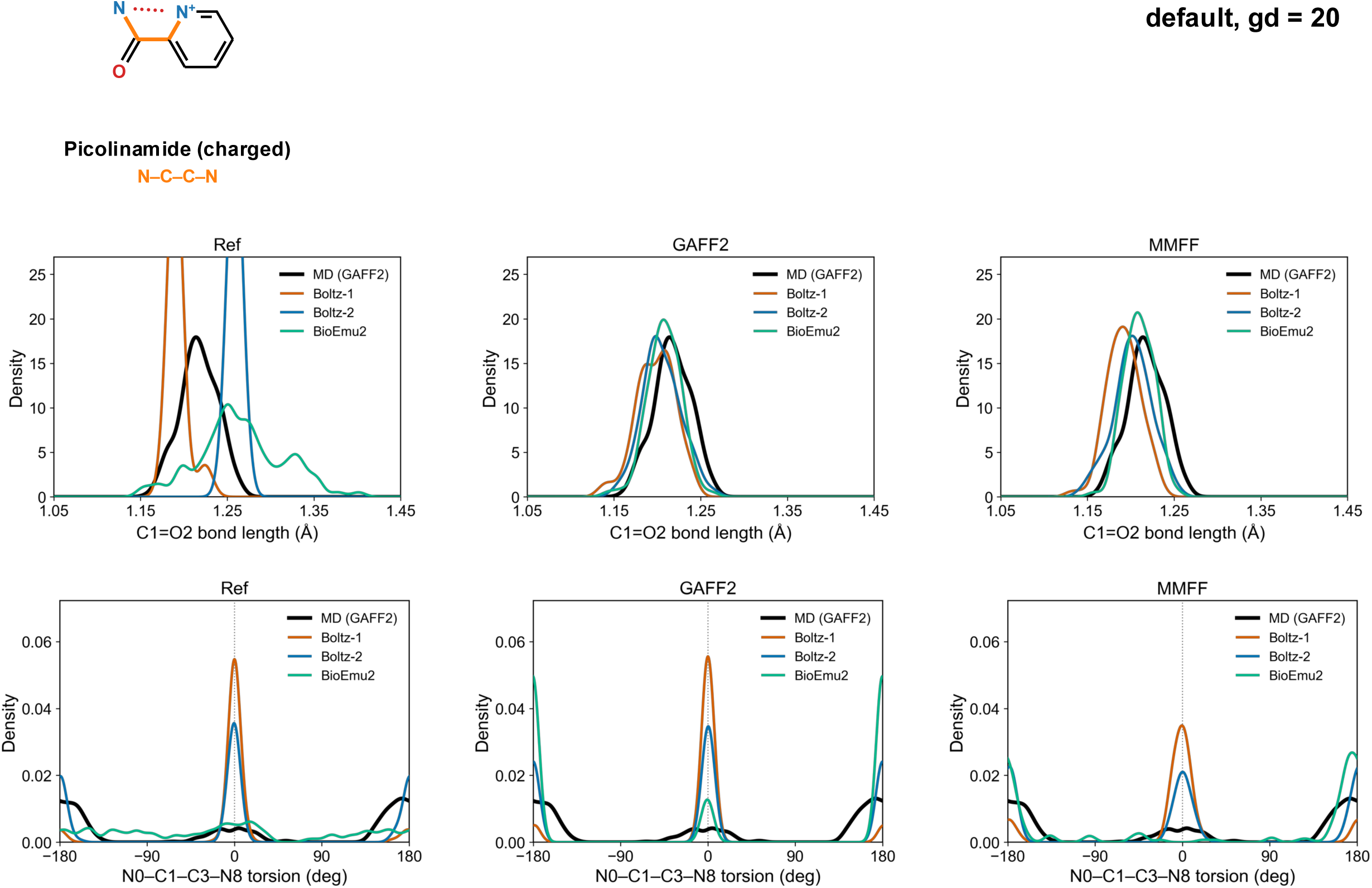
Small molecule conformation with the default FK steering and FF steering is shown below:

